# Watching robot mistakes: individual changes in visual monitoring reflect safety-related distrust when an industrial cobot makes errors

**DOI:** 10.64898/2026.12.14.773242

**Authors:** Inga Scheidemann, Jannis Steinert, Lukas Christ, Timo Habersang, Solon Philip, Bernd Kuhlenkötter, Christian Klaes, Artur Pilacinski

**Affiliations:** Institute for Physiology, Medical Faculty, Ruhr University Bochum; Chair of Production Systems, Mechanical Engineering Faculty, Ruhr University Bochum; Cécile & Oskar Vogt Institute of Brain Research, Medical Faculty and University Hospital Düsseldorf, Heinrich Heine University Düsseldorf

**Keywords:** human-robot collaboration, trust, robot errors, eye tracking, saccades, EEG

## Abstract

Collaborative robots (cobots) are increasingly deployed in workplaces, and whether people want to work with them and feel safe in doing so depends on how much they trust them. Trust is usually measured with questionnaires applied after collaboration, but cobot awareness could benefit more from markers indicating trust/distrust in real time. In this study we investigated how robot errors affect trust ratings, eye movements, pupil size and EEG, and which of these signals could serve as an online marker of distrust. Ten participants performed a handover task with an industrial dual-arm cobot that either worked without errors or, on about half of the trials, made errors, while we recorded wearable eye tracking and 32-channel EEG. Robot errors lowered trust, mainly through reduced perceived competence and safety. Average eye-movement, pupil and EEG measures, however, showed no reliable changes, either in response to single errors or over the course of the error condition. Instead, the change in each participant’s saccade rate from the no-error to the error condition predicted how unsafe they felt and how little they trusted the robot, and this relationship emerged after the first few robot errors. Only two participants showed clear physiological responses to single errors, each with a different pattern, suggesting individual rather than common mechanisms. These findings suggest that distrust of a robot making errors is expressed in individual changes of visual monitoring rather than in group-level physiological responses, and that trust monitoring in industrial settings should be calibrated to the individual operator.

## Introduction

Robots are becoming part of daily human work. From assembly lines to logistics, collaborative robots (cobots) share their workspace with human operators, and whether people can work with them efficiently and feel safe during their collaboration depends on how much they trust them. Robot performance is the strongest single driver of trust in human-robot interaction (Hancock et al., 2011), and trust decreases after robot failures (Desai et al., 2013; Salem et al., 2015; Roesler et al., 2020). Yet trust is usually measured with questionnaires applied after the interaction. Such measures cannot capture trust as it unfolds during collaboration, and self-reported trust can dissociate from how people actually collaborate with robots (Pilacinski et al., 2023).

Physiological signals offer an objective alternative to trust questionnaires. For example, eye tracking has been widely used to measure trust in automation (Kohn et al., 2021): people who trust an automated system less monitor it more often (Hergeth et al., 2016), which makes visual monitoring a natural candidate marker of distrust. EEG and pupil findings are less explored. Alpha and beta EEG power have been reported to be higher under trust and gamma power under mistrust (Oh et al., 2020), the pupil dilates after one’s own errors (Maier et al., 2019), and error-related potentials have mostly been studied in controlled, often passive observation tasks (Chavarriaga et al., 2014; Salazar-Gomez et al., 2017; Pilacinski et al., 2024). EEG combined with skin conductance can estimate trust from continuous recordings, and models calibrated to the individual perform better than general ones (Akash et al., 2018). But can such signals tell us when a human collaborator starts to distrust a robot, and can they do so for an individual operator?

In our study, we directly investigated how robot errors affect trust ratings and physiological signals during collaboration with a real industrial cobot. We asked three questions. First, which aspects of subjective trust do robot errors affect? Second, do eye-movement, pupil and EEG measures change at the group level, either after single errors or over the course of an error condition? Third, can an individual’s distrust be tracked by changes in their visual monitoring, and how quickly does such a marker become informative? Based on previous work (Hergeth et al., 2016), we expected robot errors to lower trust, and participants who distrusted the robot more to increase their visual monitoring, as measured by saccade rates.

## Materials and methods

### Participants

Ten healthy adults (3 women, 7 men; mean age 25.7 years, range 24 to 29; 9 right-handed) took part in the study. All participants gave informed consent before participating.

### Apparatus

The robot was an ABB YuMi IRB 14000, a dual-arm collaborative robot with seven axes per arm and parallel grippers, installed in the Learning and Research Factory at the Chair of Production Systems at the Ruhr-University Bochum (Figure 1A and B). Each arm handled four colored cups (green, yellow, blue and red) placed on the table in front of the robot. Eye movements and pupil diameter were recorded with Tobii Pro Glasses 3 at 100 Hz. EEG was recorded with an actiCHamp Plus amplifier and an actiCAP snap cap with 32 active gel electrodes placed according to the international 10-20 system (Brain Products, Gilching, Germany), at a sampling rate of 500 Hz with Fz as online reference. Electrode impedances were kept below 10 kΩ and checked before and after each session.

**Figure 1.**
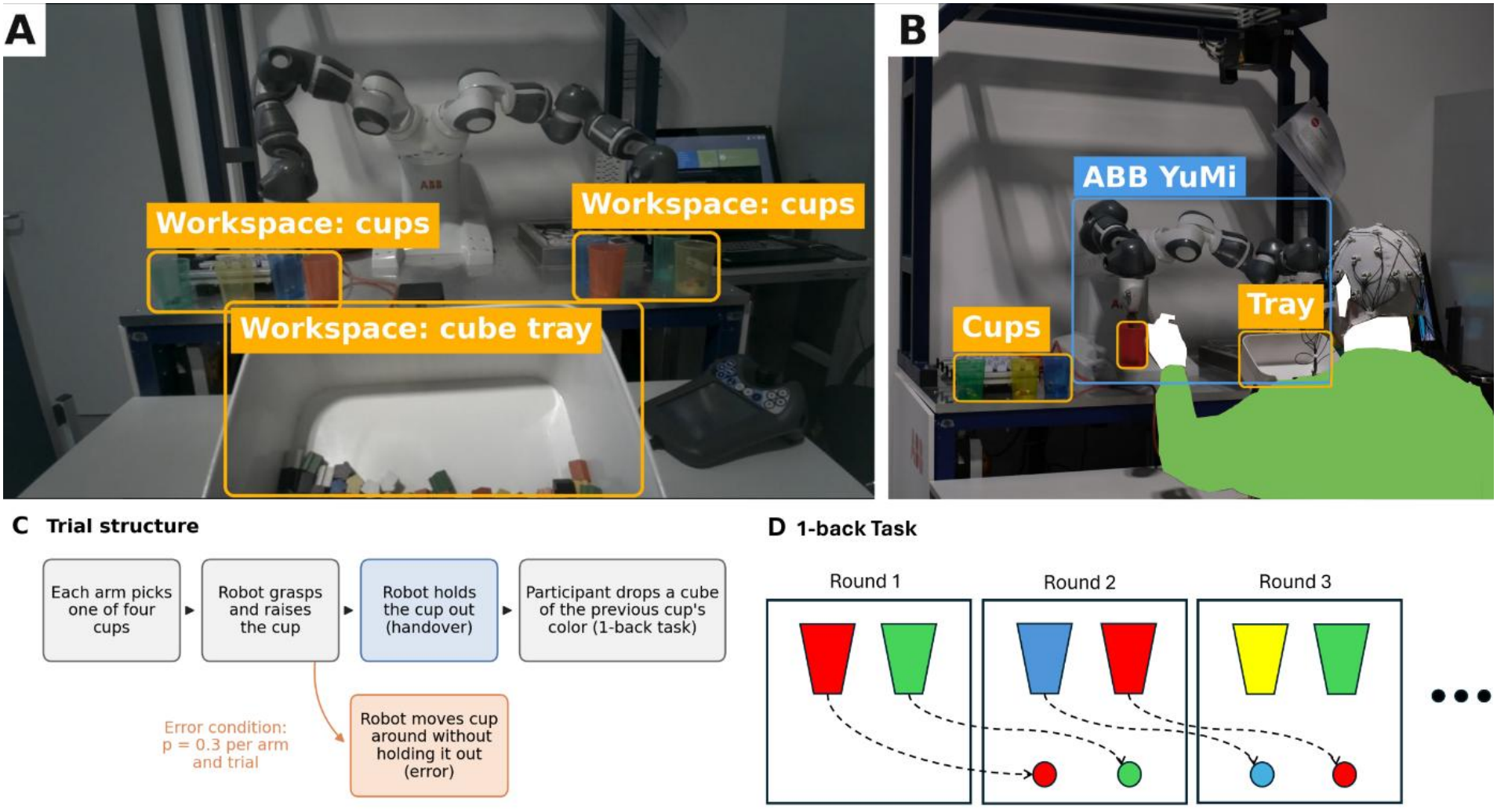
Experimental setup and task. (A) View through the participant’s eye-tracking glasses. The workspace consists of the cube tray and the colored cups held by the robot. (B) Participant wearing the EEG cap and the eye-tracking glasses next to the ABB YuMi dual-arm robot. (C) Trial structure. In each trial, each robot arm picks one of four cups, raises it and holds it out to the participant, who drops in a cube of the color of the cup presented in the previous trial (1-back task). In the error condition, each arm instead moves its cup aimlessly through the workspace. (D) 1-back Task. The color of the cubes matches the cups from the previous round.

### Task

Participants performed a repetitive handover task with a 1-back rule (Figure 1C). In each trial, both robot arms picked one of the four cups in front of it at random, raised it and held it out towards the participant. The participant then took cubes from a tray in front of them and dropped one into each cup, with each cube matching the color of the cup that the same arm had presented in the previous trial. Participants were instructed to keep placing cubes of the correct color into the cups, regardless of the robot’s behavior.

### Design and procedure

We used a within-subject design with a no-error and an error condition. In the no-error condition, the robot always presented the cups. In the error condition, each arm had a probability of 0.3 per trial of moving its cup aimlessly through the workspace instead of presenting it. Since the probability that none of the arms perform an error is 0.7 · 0.7 = 0.49, the probability for at least one arm performing an error is 1 - 0.49 = 0.51 which results in about half of all trials containing an error. Each condition lasted about five minutes, and one robot cycle about 6.5 s. The no-error condition always came first to obtain an unbiased baseline of the participant’s behavior and to avoid possible carry-over effects from the error-condition. An adaptive condition, run either before or after the error condition, is not analyzed here.

After safety instructions and informed consent, the experimenter introduced the robot and the task without explaining how the conditions differed, and participants practiced the task with correct robot cycles. After calibration of the eye tracker, participants completed the conditions with short breaks in between and rated their trust in the robot after each condition.

### Synchronization

EEG and eye-tracking data were recorded with LabRecorder (Lab Streaming Layer). The robot’s state was logged by the control software together with copies of the eye-tracking samples. We used these shared samples to convert the log timestamps to Lab Streaming Layer time (residual standard deviation 1.5 to 5.1 ms per session) and placed each robot event at the time the control software logged it, with a precision of about 40 ms. The EEG stream lagged the eye-tracking stream by about 71 ms (median across sessions, interquartile range 64 to 76 ms), which we estimated from saccadic spike potentials (Yuval-Greenberg et al., 2008) and corrected for each session; blink-related EEG artifacts confirmed a stable alignment across sessions.

### Measures

#### Trust questionnaire

After each condition, participants rated eleven statements in German on a 5-point Likert scale (Supplementary Table S1). Six statements were adapted from the Human-Robot Interaction Trust Scale (HRITS; Pinto et al., 2022), which covers risk perception, competency, benevolence and reciprocity: two items each for risk perception and competency and one item each for benevolence and reciprocity. We translated these items into German, referred them to the robot in this experiment rather than to collaborative robots in general, and simplified their wording; for example, the reciprocity item “When sharing something with (…), I believe that I will get a response” became “I feel like the robot is reacting to me”. We further added a positively worded statement on felt safety, a statement on robot mistakes, which served as a manipulation check, and three statements on general attitudes towards robots, which were not analyzed here. The risk-perception (reverse-scored), felt-safety, benevolence and competency statements formed an overall trust score (six statements; Cronbach’s α = 0.81 after the error condition). Following the HRITS dimensions, we further analyzed perceived safety, the inverse of risk perception, together with felt safety (α = 0.87), perceived competence (α = 0.84), benevolence and reciprocity.

#### Visual monitoring

Saccades were detected with our implementation of the Tobii I-VT fixation filter using its default parameters (Olsen, 2012) and expressed per second of valid gaze data: gaze direction was averaged over both eyes and smoothed with a 3-sample moving median, velocity was computed over a 20 ms window with a threshold of 30 °/s, adjacent fixations less than 75 ms and 0.5° apart were merged, and fixations shorter than 60 ms were discarded. Unlike Tobii’s default filter, our implementation did not fill in gaps in the gaze data. Saccades were counted as transitions between retained fixations, so that a gap of more than 75 ms between two fixations, such as a blink, also counted as a transition, and saccade rate was expressed per second of valid gaze data. Saccade rate indexes how often gaze shifts between locations and served as our measure of visual monitoring, analogous to the monitoring frequency used in studies of trust in automation (Hergeth et al., 2016). We computed saccade rate for each condition and in consecutive 10 s windows. Dwell time on the workspace was the proportion of gaze samples on the areas of interest formed by the cups and the cube tray, as classified by the control software.

#### Pupil size and EEG

Pupil diameter (mean of both eyes) was preprocessed and baseline-corrected following Mathôt et al. (2018). For one participant, the pupil stream failed to be recorded together with the EEG data via LSL. Pupil data for that participant therefore came from the control software’s log which captured the same pupil stream with a custom Python script. EEG was processed with MNE-Python (Gramfort et al., 2013): filtered from 0.1 to 40 Hz, re-referenced to the average, noisy channels interpolated (most often FT9 and FT10) and ocular artifacts removed with independent component analysis. One participant (P06) was excluded from EEG analyses because fewer than ten clean epochs remained. Time-locked to the onset of each robot movement towards the participant (−1 to 3 s), we analyzed event-related potentials at fronto-central sites (Fz, FC1, FC2, Cz), where error-related potentials are typically observed (Chavarriaga et al., 2014), and mu (8 to 13 Hz) and beta (13 to 30 Hz) power at sensorimotor sites (C3, Cz, C4), which is suppressed when people observe human and robot actions (Oberman et al., 2007), as well as the same measures in windows of up to 6 s after each completed robot cycle. Event-locked measures were averaged in predefined windows: pupil size 0.5 to 2.5 s after movement onset (baseline −0.5 to 0 s), saccade rate 0 to 2 s, dwell time on the workspace 0 to 1 s and 1 to 3 s, event-related potentials 200 to 300 ms and 300 to 500 ms (baseline −0.2 to 0 s), and mu and beta power 0.5 to 2 s (relative to −0.8 to −0.2 s).

### Statistical analysis

Condition effects were tested with Wilcoxon signed-rank tests, with exact p values computed from all sign permutations of the ranked differences and the matched-pairs rank-biserial correlation r as effect size, and with Bayes factors (BF10) from paired t-tests with a default Cauchy prior (Rouder et al., 2009). Effect sizes r are reported as absolute values, with the direction of effects given in the text. Relationships with ratings were tested with Spearman correlations (ρ), with Bayes factors computed on ranks, and were considered robust if they held when any single participant was left out. Within-participant reliability of saccade rate was estimated by correlating odd and even 10 s windows across participants (split-half, Spearman-Brown corrected); as neighboring windows are not independent, this estimate is an upper bound. To estimate how precisely each participant’s change in saccade rate was measured, we resampled consecutive 10 s windows within each condition with a moving-block bootstrap (blocks of three windows, 5,000 resamples, conditions resampled independently) and computed 95% percentile intervals; repeating the correlation with trust on each resample showed how strongly within-participant measurement noise affected it. To quantify how quickly the saccade marker becomes informative, we recomputed each participant’s change in saccade rate cumulatively in 10 s steps from the start of the error condition, against their full no-error condition, and correlated it with the trust ratings (bootstrapped 95% confidence intervals). We further assessed the consistency of individual estimates by correlating them, at each step, with estimates from the remaining, non-overlapping data of the error condition, as long as at least 60 s remained.

Trial-level EEG effects were additionally estimated with a hierarchical Bayesian model including participant-specific intercepts and effects, a Student-t likelihood and Normal (0, 0.5) priors on standardized effects; Bayes factors were obtained from the ratio of prior and posterior density at zero. Within each participant, erroneous and correct robot movements were compared with permutation tests (5,000 permutations; Hedges’ g) and corrected for the ten measures tested per participant with the maximum-statistic method; we report how often effects occurred and their estimated prevalence (Ince et al., 2021). Given the small sample, all analyses were exploratory, and p values were not corrected for multiple comparisons unless stated otherwise.

## Results

### Robot errors lowered perceived competence and safety

To test the impact of robot errors on trust, we compared ratings after the no-error and error conditions (Figure 2). Participants noticed the errors: the impression that the robot was making mistakes increased in 8 of 10 participants and decreased in none (1.70 ± 0.33 vs. 3.90 ± 0.35, mean ± SEM; p = 0.008; BF10 = 37.8). Robot errors lowered the overall trust score in 9 of 10 participants (4.15 ± 0.13 vs. 3.00 ± 0.26; p = 0.004; r = -1.00; BF10 = 15.3). This decrease was driven by perceived safety (4.63 vs. 3.40; lower in 9 of 10; p = 0.004; BF10 = 21.8) and perceived competence (4.10 vs. 2.75; lower in 8 of 10; p = 0.008; BF10 = 5.8), whereas benevolence did not change (2.80 vs. 2.30; p = 0.500; BF10 = 0.4). Interestingly, the impression that the robot was reacting to the participant increased after errors (1.20 vs. 2.00; higher in 5 participants and lower in none; p = 0.062; BF10 = 3.3). Trust in the no-error condition did not predict trust in the error condition (ρ = 0.03).

**Figure 2.**
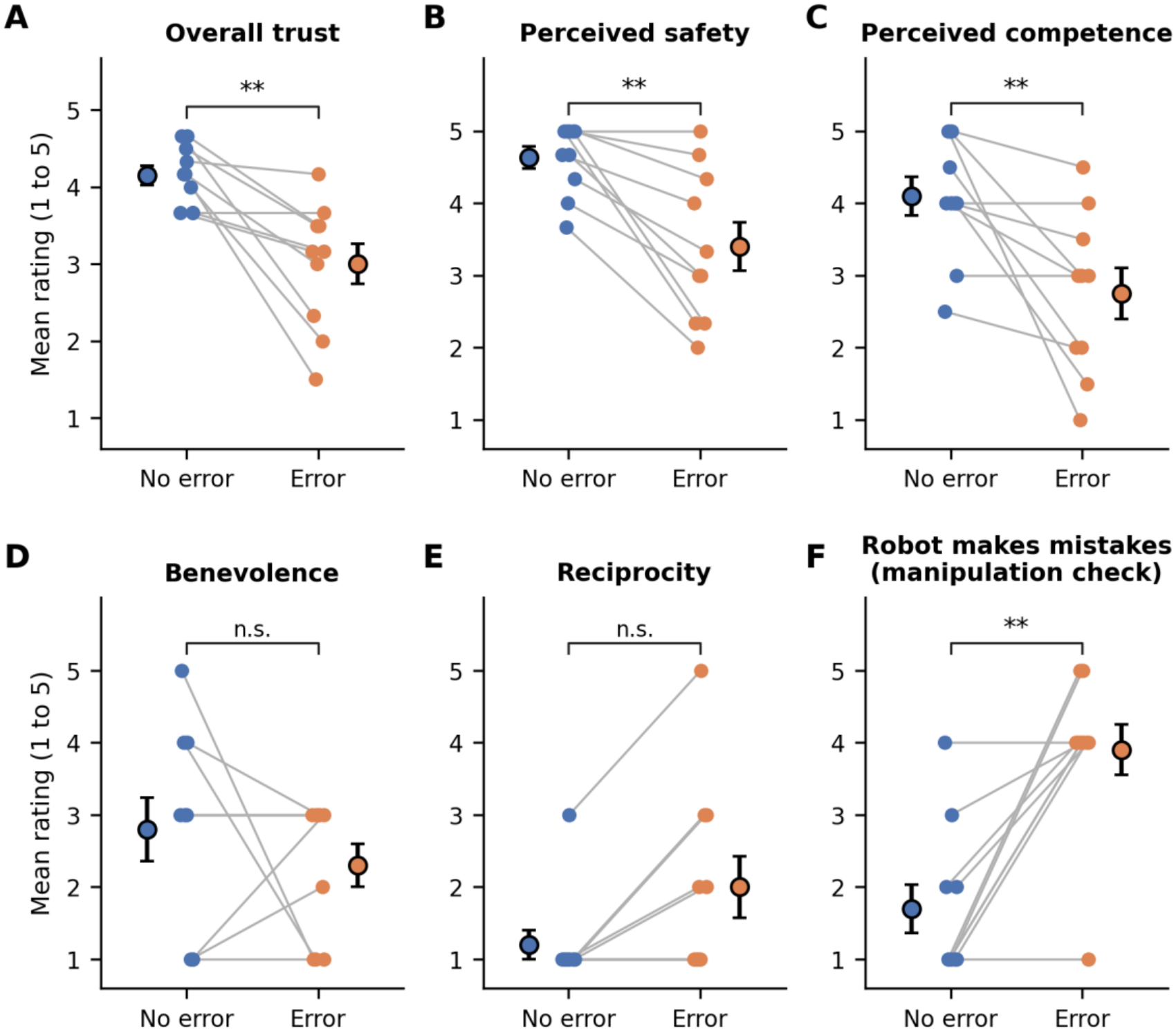
Trust ratings after the no-error and error conditions (n = 10). (A) Overall trust score (six statements). (B) Perceived safety (reverse-scored risk perception and felt safety). (C) Perceived competence. (D) Benevolence. (E) Reciprocity. (F) Impression that the robot makes mistakes (manipulation check). Small dots show individual participants and lines connect their two ratings; large dots show the mean and error bars show the standard error of the mean (SEM). Asterisks mark differences between conditions (Wilcoxon signed-rank tests; * p < 0.05; ** p < 0.01; n.s., not significant).

### Average biosignals

In contrast to the ratings, robot errors did not change average eye-movement, pupil or EEG measures. Saccade rate was 1.81 ± 0.26 per second in the no-error and 1.79 ± 0.28 in the error condition (higher in 5 of 10; p = 0.770; BF10 = 0.31; Figure 3A). Time-locked to robot movements, erroneous and correct movements did not differ in pupil size, saccade rate, dwell time on the workspace in the first second, fronto-central event-related potentials or sensorimotor mu and beta power (BF10 = 0.35 to 1.12). Only dwell time on the workspace 1 to 3 s after movement onset was lower after erroneous movements (0.534 vs. 0.570; 8 of 10 participants; p = 0.027; BF10 = 2.07), consistent with participants following the aimless cup with their eyes. The hierarchical Bayesian model indicated that mu and beta power probably decreased after erroneous movements (posterior probability of a decrease 0.89 and 0.90), but the evidence remained inconclusive (BF10 = 0.57 and 0.53). In windows of up to 6 s after the robot completed an erroneous cycle, only pupil size during the robot’s next movement was larger than after a correct cycle (7 of 10 participants; p = 0.027; BF10 = 6.1); all other measures showed no differences (BF10 = 0.31 to 1.32).

**Figure 3.**
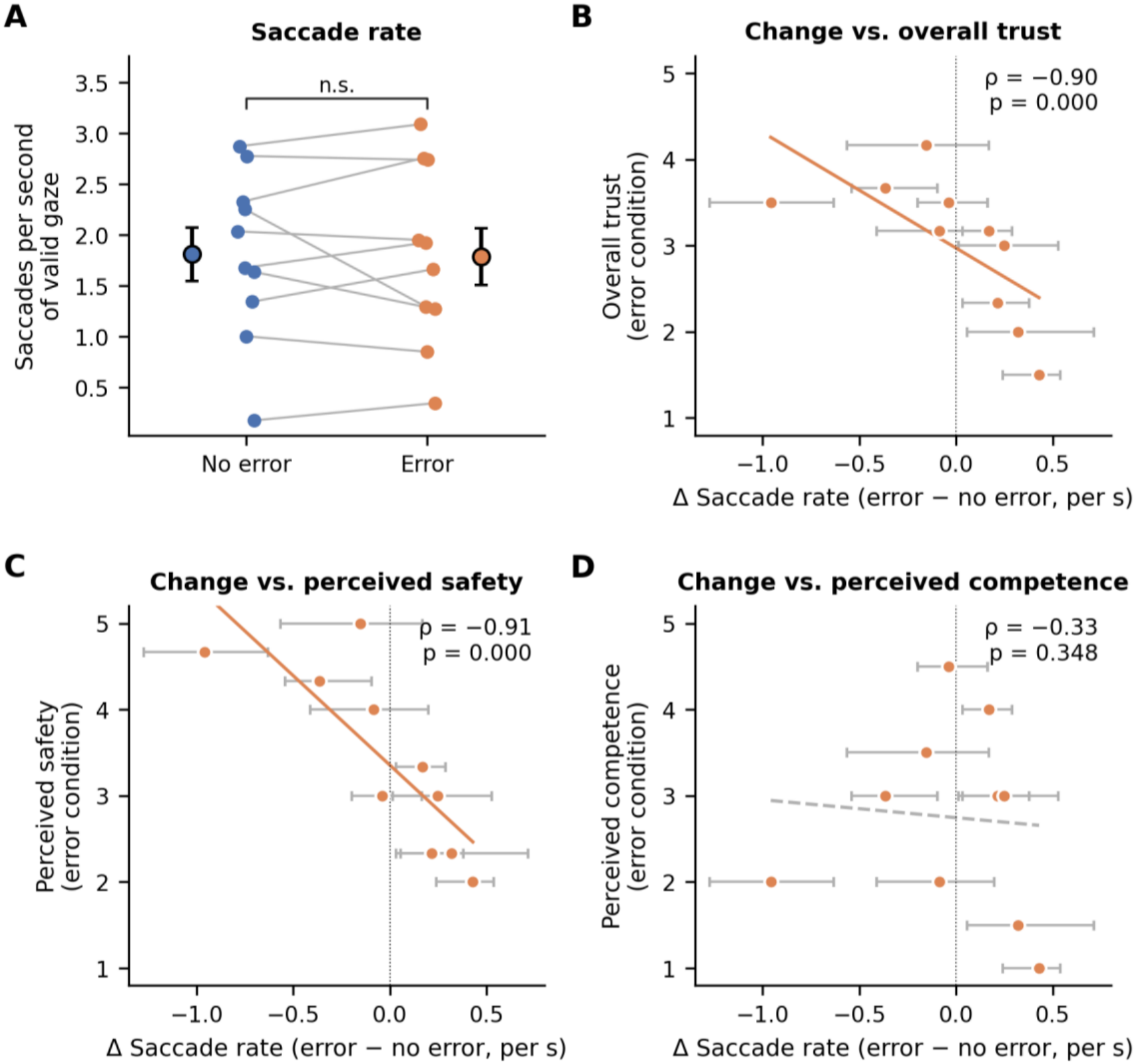
Saccade rate and trust (n = 10). (A) Saccades per second of valid gaze in the no-error and error conditions; small dots show participants, lines connect their two values, and large dots show means ± SEM (n.s., Wilcoxon signed-rank test). (B to D) Change in saccade rate from the no-error to the error condition against the overall trust score (B), perceived safety (C) and perceived competence (D) rated after the error condition. Each dot represents one participant. Horizontal error bars show 95% block-bootstrap intervals of each participant’s change. Solid lines show significant and the dashed line a non-significant least-squares fit, for illustration; statistics are Spearman’s rank correlations (ρ).

### Individual changes in visual monitoring tracked safety-related distrust

Although saccade rate did not change on average, participants differed in how their visual monitoring changed when the robot made errors (Figure 3A). The change in saccade rate from the no-error to the error condition scaled with trust in the robot: participants whose saccade rate increased trusted the robot less (ρ = −0.90; p = 0.000; BF10 = 76.1; Figure 3B). This relationship was specific to perceived safety (ρ = −0.91; p = 0.000; BF10 = 135.7; Figure 3C) and was not detected for perceived competence (ρ = −0.33; p = 0.348; BF10 = 0.6; Figure 3D). Both relationships held when any single participant was left out (largest p = 0.003) and were not explained by changes in the proportion of valid gaze data (ρ = −0.21). They also held when the added felt-safety statement was left out of the overall trust score (ρ = −0.81; BF10 = 13.1). Saccade rate was highly stable within participants (split-half reliability 0.99 in the no-error and 1.00 in the error condition). Individual changes were also measured precisely: the 95% bootstrap interval of the change excluded zero in 7 of 10 participants (6 of 10 with 60 s blocks; Figure 3B to D), the within-participant standard error (median 0.12 saccades per second) was small compared with the spread of changes across participants (SD 0.404), and resampling within-participant noise left the correlation with overall trust largely unchanged (median ρ = −0.85, 95% interval −0.95 to −0.64).

We next asked when this marker becomes informative. The cumulative change in saccade rate from the start of the error condition, against each participant’s no-error condition, was unrelated to later trust before the first robot error (15 s: ρ = 0.10; first error after a median of 22 s, range 16 to 37 s). The relationship emerged after the first robot errors (35 s: ρ = −0.77; 65 s: ρ = −0.79, BF10 = 9.3) and was strong after a median of five errors (75 s: ρ = −0.79, BF10 = 10.1), reaching ρ = −0.84 after 5 min (BF10 = 21.8; Figure 4A). Confidence intervals were wide because of the small sample, whereas the point estimates were stable from about 65 s on. Perceived safety followed the same course (5 min: ρ = −0.88, BF10 = 47.0). Individual estimates were consistent early on: from 65 s on, they agreed with estimates from the remaining, non-overlapping data of the error condition (ρ = 0.78 to 0.93; Figure 4B). Changes in saccade rate within the no-error condition did not predict trust (ρ = −0.34, p = 0.33).

**Figure 4.**
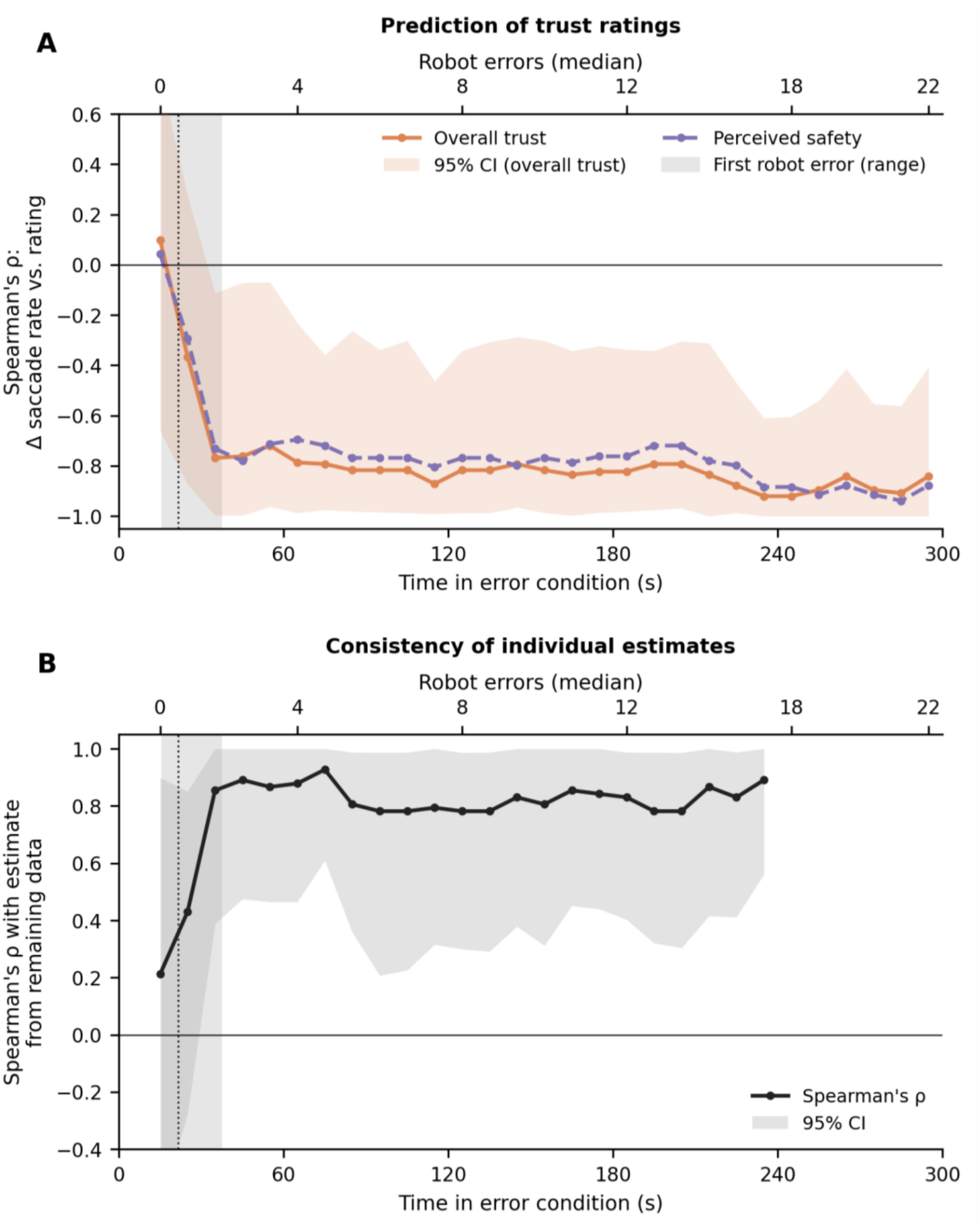
Time course of the relationship between saccade rate and trust. (A) Spearman’s ρ between the cumulative change in saccade rate (error condition from its start up to the given time, against the full no-error condition) and the overall trust score (solid line) and perceived safety (dashed line) rated after the error condition, in 10 s steps. The band shows bootstrapped 95% confidence intervals for overall trust (2,000 resamples). (B) Consistency of individual estimates: Spearman’s ρ between the participants’ cumulative estimates at each step and their estimates from the remaining, non-overlapping data of the error condition (shown while at least 60 s remained); the band shows bootstrapped 95% confidence intervals. In both panels, the top axis gives the median number of robot errors experienced, and the grey band and dotted line mark the first robot error (range and median across participants).

### Physiological responses to single errors

Within participants, physiological responses to single errors were rare (Supplementary Figure S1). Comparing erroneous with correct movements, 12 of 94 tests reached p < 0.05, more than the 4.7 expected by chance (binomial p = 0.003), but after correction for the ten measures per participant only two participants showed significant responses. P04 showed a larger pupil after erroneous movements (g = 0.80), and P11 a larger pupil (g = 1.30) together with decreased mu and beta power (g = −0.97 and −1.02). The estimated proportion of the population showing pupil responses to single errors was low (Bayesian prevalence 0.16, 95% interval 0.02 to 0.49; Ince et al., 2021).

## Discussion

We observed that robot errors lowered trust, mainly through reduced perceived competence and safety, but did not change average eye-movement, pupil or EEG measures. Instead, each participant’s change in saccade rate from the no-error to the error condition tracked how unsafe they felt and how little they trusted the robot, and this marker became informative after the first few robot errors. Physiological responses to single errors were rare and differed between individuals. Interestingly, robot errors also tended to increase the impression that the robot was reacting to the participant, in line with reports that a robot making errors can be liked more than a flawless one (Mirnig et al., 2017).

Our results are in line with the inverse relation between visual monitoring and trust in automation (Hergeth et al., 2016; Kohn et al., 2021), and they specify it: monitoring scaled with perceived safety rather than with perceived competence. In other words, participants who felt endangered by the robot’s errors watched it and the workspace more, whereas their judgment of the robot’s skill did not relate to how they looked. This suggests that monitoring serves to manage risk rather than to evaluate performance. It may also explain why errors lowered competence ratings in nearly everyone without changing average monitoring: whether a participant increased or decreased monitoring was related to how unsafe they felt.

Interestingly, single errors left little physiological trace. We found no error-related potentials, which are usually studied in controlled observation tasks with precisely timed errors (Chavarriaga et al., 2014), and no reliable alpha suppression after errors, which is well documented after people’s own errors (Carp & Compton, 2009). Robot errors in our task unfolded over seconds and were interleaved with correct movements, which may have blurred such responses. The probable decrease of sensorimotor mu and beta power after erroneous movements, which resembles the mu suppression observed when people watch robot actions (Oberman et al., 2007), and the larger pupil during the robot’s next movement, point to subtle effects of observing robot errors that a larger sample would need to confirm. Only two participants showed clear responses to single errors, each with a different pattern.

In our opinion, these results have practical implications for trust testing in industrial settings. Distrust did not show as a common physiological response but as an individual change relative to each operator’s own baseline. A trust monitor would therefore need a short calibration period with an error-free robot and would compare each operator with themselves rather than with group thresholds, in line with the advantage of individualized trust models (Akash et al., 2018). Saccade rate is well suited for this purpose: it can be derived online from wearable eye tracking with a simple velocity filter, it was highly stable within participants, and it became informative after the first few errors. Combining it with individual pupil or EEG signatures, as proposed in our framework for sensor fusion in human-robot collaboration (Pilacinski et al., 2024), may further improve such monitoring.

### Limitations and potential confounds

While our main result held when any single participant was left out and when within-participant measurement noise was resampled, we identify a number of limitations to be addressed by future studies. First, due to institutional limitations the sample was small (n = 10), and EEG and pupil analyses were exploratory rather than hypothesis-driven. While our saccade results were robust, we acknowledge limited power especially for EEG data. Second, our questionnaire was a German adaptation of the HRITS with an added felt-safety statement and was not validated separately, although the overall trust score was internally consistent (α = 0.81). Third, trust was rated only once per condition, so the saccade marker was validated across participants and not against each participant’s changing trust. Would saccade rate track an individual’s trust as it decreases and recovers? Repeated trust probes during collaboration could answer this. Fourth, the no-error condition always came first, so differences between conditions may include time on task; a constant order effect, however, cannot explain the relationship between saccade rate and trust across participants. Fifth, erroneous robot movements differed physically from correct ones, which may affect eye movements directly. Lastly, robot events were placed at the time the control software logged them, which limits timing precision to about 40 ms, and the EEG stream required a lag correction. Future studies should synchronize robot, eye tracker and EEG with hardware triggers, and a Bayes factor design analysis (Schönbrodt & Wagenmakers, 2018) can determine the sample needed to confirm the smaller physiological effects.

## Conclusions

Robot errors lower trust, mainly by reducing perceived competence and safety. Distrust of a robot making errors, however, does not appear as a common physiological response but as an individual change in visual monitoring that tracks perceived safety and becomes informative after the first few errors. We conclude that saccade rate, calibrated to the individual operator, is a promising near-real-time marker of distrust for adaptive cobots and for trust testing in industrial settings.

## Acknowledgements

The authors want to thank Tunahan Kanik and Merve Celik for their help with data collection.

## Author contributions

I. S. designed the experiment, collected data, analyzed data, and edited the manuscript. J.S. designed the experiment, co-wrote and edited the manuscript. S.P. co-analyzed the data. T.H. and L.C. helped programming the robot. A.P. co-designed the experiment, co-analyzed data, wrote and edited the manuscript. All authors edited the manuscript.

## Data availability

The dataset (EEG, eye tracking, robot events and trust ratings) is available on Zenodo https://doi.org/10.5281/zenodo.24833763

## Notes

https://doi.org/10.5281/zenodo.24833763

### Competing Interest Statement

The authors have declared no competing interest.

