## Supplementary Material for "Watching robot mistakes: individual changes in visual monitoring reflect safety-related distrust when an industrial cobot makes errors"

*Supplementary Table S1. Questionnaire statements rated after each condition on a 5-point Likert scale. The German statements were administered; English translations by the authors. HRITS source items are quoted from Pinto et al. (2022), where (…) stands for the system being rated.*

| Item | Statement as administered (German) | English translation | Source | Use in the analysis |
| --- | --- | --- | --- | --- |
| 1 | Ich glaube, es kann zu negativen Konsequenzen kommen, wenn ich mit dem Roboter interagiere. | I think there could be negative consequences when interacting with the robot. | HRITS risk perception: “I believe that there could be negative consequences when using (…)” | Overall trust and perceived safety (reverse-scored) |
| 2 | Ich habe das Gefühl, dass ich vorsichtig sein muss, wenn ich mit dem Roboter interagiere. | I feel like I have to be careful when interacting with the robot. | HRITS risk perception: “I feel I must be cautious when using (…)” | Overall trust and perceived safety (reverse-scored) |
| 3 | Ich habe mich bei der Zusammenarbeit mit dem Roboter sicher gefühlt. | I felt safe during the collaboration with the robot. | Added | Overall trust and perceived safety |
| 4 | Ich glaube, dass der Roboter in meinem besten Interesse handelt. | I believe that the robot is acting in my best interest. | HRITS benevolence: “I believe that (…) will act in my best interest” | Overall trust and benevolence |
| 5 | Der Roboter ist kompetent und effektiv. | The robot is competent and effective. | HRITS competency: “I think that (…) is competent and effective in (…)” | Overall trust and perceived competence |
| 6 | Der Roboter führt seine Rolle gut aus. | The robot performs its role well. | HRITS competency: “I think that (…) performs its role as (…) very well” | Overall trust and perceived competence |
| 7 | Ich habe das Gefühl, dass der Roboter auf mich reagiert. | I feel like the robot is reacting to me. | HRITS reciprocity: “When sharing something with (…), I believe that I will get a response” | Reciprocity |
| 8 | Ich habe das Gefühl, der Roboter macht Fehler oder könnte Fehler machen. | I feel like the robot is making mistakes or could make mistakes. | Added | Manipulation check |
| 9 | Nach dem Versuch fühle ich mich | After the experiment, I feel | Added | Not analyzed |

| Item | Statement as administered (German) | English translation | Source | Use in the analysis |
| --- | --- | --- | --- | --- |
| | sicherer im Umgang mit Robotern als vorher. | safer in interacting with robots than before. | | |
| 10 | Ich kann mir vorstellen, mir im Beruf von einem Industrieroboter helfen zu lassen. | I can imagine being assisted by an industrial robot in my job. | Added | Not analyzed |
| 11 | Ich kann mir vorstellen, mir im privaten Alltag von einem Industrieroboter helfen zu lassen. | I can imagine being assisted by an industrial robot in my everyday life. | Added | Not analyzed |

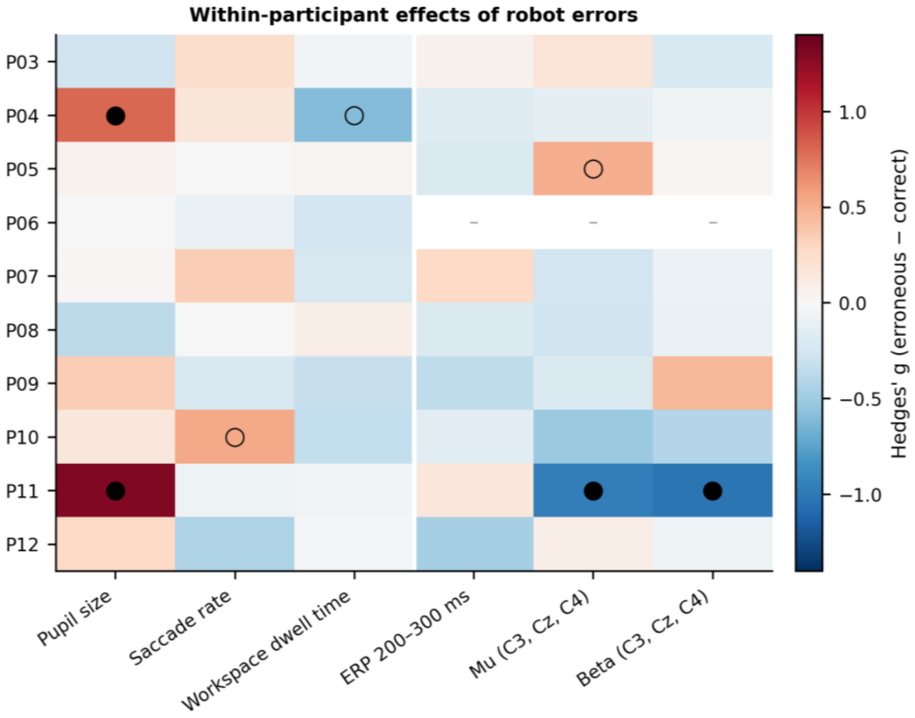


*Supplementary Figure S1. Physiological responses to single robot errors, per participant. Colors show the effect size (Hedges’ g) of erroneous minus correct robot movements in the error condition; red indicates larger values after erroneous movements. Open circles mark effects with $p < 0.05$ (permutation tests); filled circles mark effects that remain significant after correction for the ten measures tested per participant. Measures: pupil size 0.5 to 2.5 s, saccade rate 0 to 2 s and dwell time on the workspace 1 to 3 s after movement onset; event-related potential (ERP) at Fz, FC1, FC2 and Cz from 200 to 300 ms; mu (8 to 13 Hz) and beta (13 to 30 Hz) power at C3, Cz and C4 from 0.5 to 2 s. EEG was not analyzed for P06. Shown are*

*six of the ten measures tested; the other four were dwell time 0 to 1 s, ERP 300 to 500 ms, and alpha (8 to 13 Hz) power at T7/T8 and at O1/O2.*
